# Comparative computational analysis of ribosomal RNA fragments and their targets from AGO1 and AGO2 CLASH datasets

**DOI:** 10.64898/2026.12.14.774024

**Authors:** Sathyanarayanan Vaidhyanathan, Andrey Grigoriev

**Affiliations:** Department of Biology, Center for Computational and Integrative Biology, Rutgers University, Camden, New Jersey 08102, USA

**Keywords:** Ribosomal RNA, rRNA fragments, Argonaute, CLASH, gene regulation, rRF biogenesis

## Abstract

Ribosomal RNA fragments (rRFs) are non-randomly generated small RNAs that may regulate gene expression in a miRNA-like manner. Whether the rRFs associated with different AGO paralogs diverge in their repertoires and targets has not been examined. We compared two independent datasets from AGO1- and AGO2-immunoprecipitated HEK293 cells, mapping chimeric CLASH reads to the rRNA genes and an updated human genome assembly to recover rRF-target pairs for each AGO. In both datasets, rRFs mostly originated from the same regions of the 45S precursor. Under a stringent threshold of two independent chimeras, 2,542 rRFs common to both datasets were found paired with mRNAs (predominantly, 3’UTR). Unlike dataset-specific ones, these common rRFs showed the strongest preference for boundaries between pyrimidines and adenosines in single-stranded rRNA regions. Numerous mRNA-containing chimeras of specific rRFs allowed us to derive putative targeting motifs, further supporting non-random pairing, and 99 common rRFs carried motifs in both datasets. Motif-containing target regions frequently showed low icSHAPE reactivity, motivating the hypothesis that some rRFs recognize structured sites and may influence their remodeling. In a cross-species comparison, motif positions relative to crosslinking sites appear conserved between rRFs found in human AGO CLASH and mouse AGO2 PAR-CLIP datasets. In AGO1, such motif positioning matches our earlier tRF CLASH chimera model; AGO2 shows the same shift, without reaching significance. Our computational findings identify shared features of AGO-associated rRFs alongside dataset-dependent differences in their targets, raising the possibility that the associated AGO paralog contributes to target selection.

## Introduction

RNA interference (RNAi) is facilitated by the Argonaute (AGO) protein, which provides a site for guide-target RNA interaction (Hutvagner and Simard 2008). Recent advances in the field studying such small RNA (sRNA) guides led to the discovery of fragments generated from unexpected classes of RNAs. Notably, some of these fragments derive from RNAs with textbook functions, such as transfer RNA (tRNA) and ribosomal RNA (rRNA). The most studied sRNAs, microRNAs (miRNAs), typically 20-23 nt in size, are loaded into AGO proteins and guide silencing of target mRNAs through seed pairing, mainly at 3’UTRs (Lee et al. 1993; Bartel 2009). tRNA-derived fragments (tRFs) and rRNA-derived fragments (rRFs) were initially considered random degradation products in most sRNA analyses but were later found to be precisely cleaved and loaded into AGO, where they may regulate gene expression similarly to miRNAs, and are present across all kingdoms of life (Cole et al. 2009; Haussecker et al. 2010; Kumar et al. 2014; Kuscu et al. 2018; Lambert et al. 2019). The fragments may operate via either miRNA-like mechanisms (Miyoshi et al. 2010; Karaiskos and Grigoriev 2016; Kim et al. 2017; Kuscu et al. 2018; Lambert et al. 2019) or in ways that are distinctly different from these mechanisms (as we reviewed recently (Vaidhyanathan et al. 2025)). For example, some act by interacting with RNA-binding proteins (RBPs), as seen with G-rich tRFs in Klotho-knockout mice, which bind RBPs involved in the spliceosome and mRNA decay (Dubnov et al. 2024). Others take on aptamer-like roles by engaging with Toll-like receptors (Yu et al. 2025). tRFs have also been found to bind directly to ribosomes (Gebetsberger et al. 2012) or to interact with both RBPs and mRNA, as does the 5’ LysTTT tRF, which reduces ferroptosis and promotes neuronal survival under stress (Monash et al. 2025). Yet both AGO-loaded and not-loaded tRFs appear to often utilize linear complementary matches to their targets. In *Drosophila*, multiple tRFs associated with AGO demonstrate strong 7-mer seed matches to conserved regions of target mRNA 3′ UTRs, resembling typical miRNA targeting (Karaiskos et al. 2015). tRFs can directly engage with the translation machinery; for instance, a 3′ LeuCAG tRF enhances *RPS28* translation by unwinding the transcript secondary structure and aids ribosome biogenesis in mice and humans (Kim et al. 2017), whereas other tRFs repress targets in flies and humans (Maute et al. 2013; Wang et al. 2013; Luo et al. 2018). Such accumulating evidence demonstrates that the same fragment class can exert different regulatory effects across species and contexts.

Like the more established tRFs, rRFs—historically overlooked in sRNA studies—display comparable patterns of conservation and potential functional importance across species and have been implicated in gene regulation. For example, rRFs have been reported in a wide range of organisms, including black pepper, *Arabidopsis*, rice, Chinese cabbage, *Drosophila*, ticks, mice, and humans, where they often originate from precise cleavage sites within mature rRNAs or at their ends and vary by tissue, stress, sex, and ethnicity (Calabrese and Sharp 2006; Wang et al. 2011; Chak et al. 2015; Asha and Soniya 2017; Chen et al. 2017; Chu et al. 2017; Li 2019; Cherlin et al. 2020). Individual rRFs have also been associated with the cleavage or repression of ribosomal protein mRNAs, as well as with apoptosis and reduced proliferation in human cells, suggesting a potential role in gene regulation (Asha and Soniya 2017; Chen et al. 2017; Chu et al. 2017; Li 2019). Recent studies have highlighted the potential role of rRFs in cancer, including their promise as biomarkers for early detection and relapse prediction (Sikosek et al. 2023; Diamantopoulos et al. 2024; Gu et al. 2025). rRFs may also have relevance to cancer therapy, warranting further investigation into their diagnostic and therapeutic applications (Qiao et al. 2023). Although more evidence has accumulated, biogenesis, mechanism of action, and especially the function of rRFs remain poorly understood, as most sRNA experiments neglect them. Several large-scale studies have addressed rRFs, yet the emphasis was mostly on their abundance, expression patterns, and localization (Cherlin et al. 2020; Cherlin et al. 2024). However, rRF function cannot be understood without focusing on their specific targets.

The CLASH (Crosslinking, Ligation, and Sequencing of Hybrids) protocol, initially developed to study miRNAs (Helwak et al. 2013), provides data on pairing of AGO-loaded sRNA with their targets, linked together in chimeric reads. We have previously re-analyzed the existing AGO1 CLASH dataset to examine rRFs and tRFs, as well as their respective pairings in chimeras with potential target molecules (Guan et al. 2020; Guan and Grigoriev 2021; Guan et al. 2021). Evidence from those studies shows that both AGO-associated tRFs and rRFs resemble miRNAs: they are generated non-randomly, show stronger binding to their targets than to shuffled fragment-target pairs, and mainly target the 3’ UTR region of the mRNA. Notably, AGO1-associated rRFs were preferentially cut between pyrimidine and adenosine residues within single-stranded regions of the mature rRNAs (Guan and Grigoriev 2021). In that paper, we also suggested another mode of action: rRFs might regulate translation by unwinding target mRNAs (Guan and Grigoriev 2021), as several rRFs potentially targeted exactly the same region reported for the tRF LeuCAG above (Kim et al. 2017). Motif positions on rRFs were also non-random relative to AGO crosslinking sites (Guan and Grigoriev 2021), and a theoretical chimera-orientation model linking motif position to ligation outcome in CLASH was subsequently developed for tRFs (Guan et al. 2021), yet whether it extends to rRFs has not been tested.

Humans have four Argonaute paralogs (AGO1–AGO4), which bind small RNA guides and help deliver them to specific targets (Meister 2013). Despite functional and structural overlaps, these paralogs are not interchangeable; notably, AGO2 is the primary mammalian slicer (Liu et al. 2004; Meister et al. 2004). Additionally, the paralogs differ in their guide loading preferences (Burroughs et al. 2011; Müller et al. 2022), relative abundance (Dueck et al. 2012; Valdmanis et al. 2012), and distribution between the cytoplasm and the nucleus (Sarshad et al. 2018). Consistent with its unique role, Ago2 is the only paralog whose single knockout causes embryonic lethality in mice, whereas Ago1, Ago3, and Ago4 nulls remain viable (Liu et al. 2004; Morita et al. 2007). Since the fate of a sRNA is partially determined by its association with a specific AGO protein, it is conceivable that the same group of rRFs could be selectively sorted and utilized differently by each paralog. In *Drosophila*, we previously showed that both distinct and identical sequences loaded into AGO1 and AGO2, but aging changed the abundance of such loaded miRNAs (Abe et al. 2014), tRFs (Karaiskos et al. 2015), and rRFs (Guan and Grigoriev 2020). Yet whether human AGO1 and AGO2 load the same or different rRFs—and whether these may bind different targets—remains unstudied. Our previous characterization of rRF-target pairs, now available in the rRFTargetDB (Guan et al. 2025), was based on the human AGO1 CLASH dataset, which at best captures only one facet of these interactions.

The recent release of the AGO2 CLASH dataset (Hejret et al. 2023) enables a cross-dataset rRF comparison, which we undertook in this study. We re-examined the AGO1 data in detail using the telomere-to-telomere (T2T) human genome assembly to identify rRF-target pairs and applied the same analysis pipeline to the AGO2 dataset. We analyzed these two interactomes to compare potential rRF target engagement and binding sequence motifs and to generate hypotheses about whether the AGO protein associated with each fragment influences its targeting. Because the datasets come from separate experiments, these differences may reflect experimental factors as well as paralog biology, and we discuss them both.

Many of our earlier observations hold in this comparative analysis, and it reveals several novel findings. Despite technical differences between the datasets, rRFs in both datasets originate from the same rRNA regions, have boundaries that lie predominantly in single-stranded regions, and preferentially pair with 3′UTRs. The rRFs shared between datasets show the strongest pyrimidine–adenosine boundary signatures at both termini and more frequent correspondence with independently sequenced cyclic-phosphate rRF boundaries than dataset-restricted rRFs. Target-derived motifs occupy concordant positions on 99 of these shared rRFs, indicating that the same region of each rRF pairs with targets in two independent experiments. Motif placement relative to AGO crosslinking sites extends the chimera-orientation model we proposed for tRFs to rRFs, with significant support in AGO1 and a similar trend in AGO2. To our knowledge, this is also the first detailed characterization of rRF–target pairs in AGO2 CLASH data, and it confirms our earlier AGO1 findings under stricter filtering. Dataset-specific rRFs differ in terminal nucleotide composition, and identical rRFs often pair with different genes in the two datasets. Because the datasets differ in protocol as well as in AGO paralog, we treat these differences as hypotheses for future testing rather than as evidence of paralog-specific selection. Our computational analysis highlights the potential regulatory roles of rRFs and their relationship with AGOs. In the text below, ‘target’, ‘binding’, and ‘interaction’ abbreviate putative targets, binding, and interactions inferred computationally from the previous CLASH experiments.

## Results

### Dataset processing and identification of supported rRF-RNA pairs

To identify RNA interactions captured by CLASH, we analyzed AGO1- and AGO2-IP CLASH datasets from HEK293 cells (Helwak et al. 2013; Hejret et al. 2023). To minimize noise, we aligned preprocessed reads to the T2T genome (Nurk et al. 2022) and removed those that were fully aligned to it, thereby excluding likely nonchimeric reads. Both datasets were generated in the same cell background with related protocols. Helwak et al. performed CLASH on HEK293 Flp-In T-REx cells expressing PTH-tagged AGO1 (Helwak et al. 2013), while Hejret et al. applied a similar protocol, with some modifications, to a HEK293 Flp-In T-REx line expressing PTH-tagged AGO2 provided by the Tollervey lab, which generated the AGO1 data (Hejret et al. 2023). The preparations differed in ways that could affect the analyses below: AGO2 libraries had a shorter RNase A/T1 digestion (5 min vs. 7 min at the same enzyme level), lacked the denaturing gel purification of crosslinked ribonucleoprotein (RNP) used for AGO1, and their 5′ adapter includes a 6-nt unique molecular identifier (UMI), which is not present in the AGO1 libraries (Helwak et al. 2013; Hejret et al. 2023). The UMI facilitates the identification of independent molecules within the AGO2 dataset. In contrast, AGO1 reads are derived from amplification rather than the total recovered material, including PCR duplicates, and cannot be deduplicated at the molecule level, due to the absence of a reliable identifier.

Given such differing definitions of a read between the two CLASH datasets, we used stringent filters to mitigate noise and ensure high-confidence rRF-target pairs. We retained rRF–target pairs supported by at least two independently recovered chimeras. For the same rRFs in AGO1, independence was supported by distinct target-fragment boundaries differing by at least five nucleotides, or by recovery from separately prepared libraries after within-library sequence collapsing. For AGO2, independence was established by UMI-based deduplication. We call each of these independently recovered chimeras a “unique hybrid” (UH), and classify them into two orientations according to the location of the guide and target within the chimera (see Methods). In forward pairs, the rRF precedes the target in the read (5’ rRF - target 3’), whereas in reverse pairs the order is inverted. We refer to our filter as 2UH, retaining only rRF-target pairs supported by at least two UHs. For AGO1, identical chimera sequences were collapsed within each library, and an rRF–target pair was retained only if supported by a minimum of two UHs (two UHs in one library or one UH in at least two libraries). For AGO2, pairs were retained when supported by at least two UMI-deduplicated molecules.

This approach with dataset-specific criteria reduces differences in support between the two datasets. Compared to our previous analysis (that used two supporting reads) (Guan and Grigoriev 2021), numerous identical chimeric reads are now removed from the AGO1 dataset as we require two UHs, but this safeguards against PCR duplicates and is far more stringent. Because AGO identity is confounded with the protocol/technical details above, we describe our results as differences between the AGO1 and AGO2 datasets rather than between the paralogs themselves.

In both AGO datasets, we identified chimeras composed of rRF guides paired with diverse target groups, including mRNA, tRNA, miRNA, and other ncRNAs, though their proportions differed (Figure 1). Additionally, we noted many rRF-rRF chimeras, which may have resulted from overexpression of the AGO protein during the CLASH experiments. After excluding these pairs and chimeras without target hits, the primary target differed between the two datasets: tRNA was predominantly targeted by AGO1 rRFs, while mRNA showed an opposite trend, with 39% of AGO2 rRF-targets compared to 22% for AGO1. The distribution of ncRNA and miRNA remained relatively similar between the two datasets, with miRNA accounting for 24–25% and ncRNA for 13–15% of the total target pool (Figure 1). We note that stringent filtering and the absence of UMIs in AGO1 data may affect these statistics and should not be interpreted as paralog-specific preferences (see section discussing UH below).

**Figure 1.**
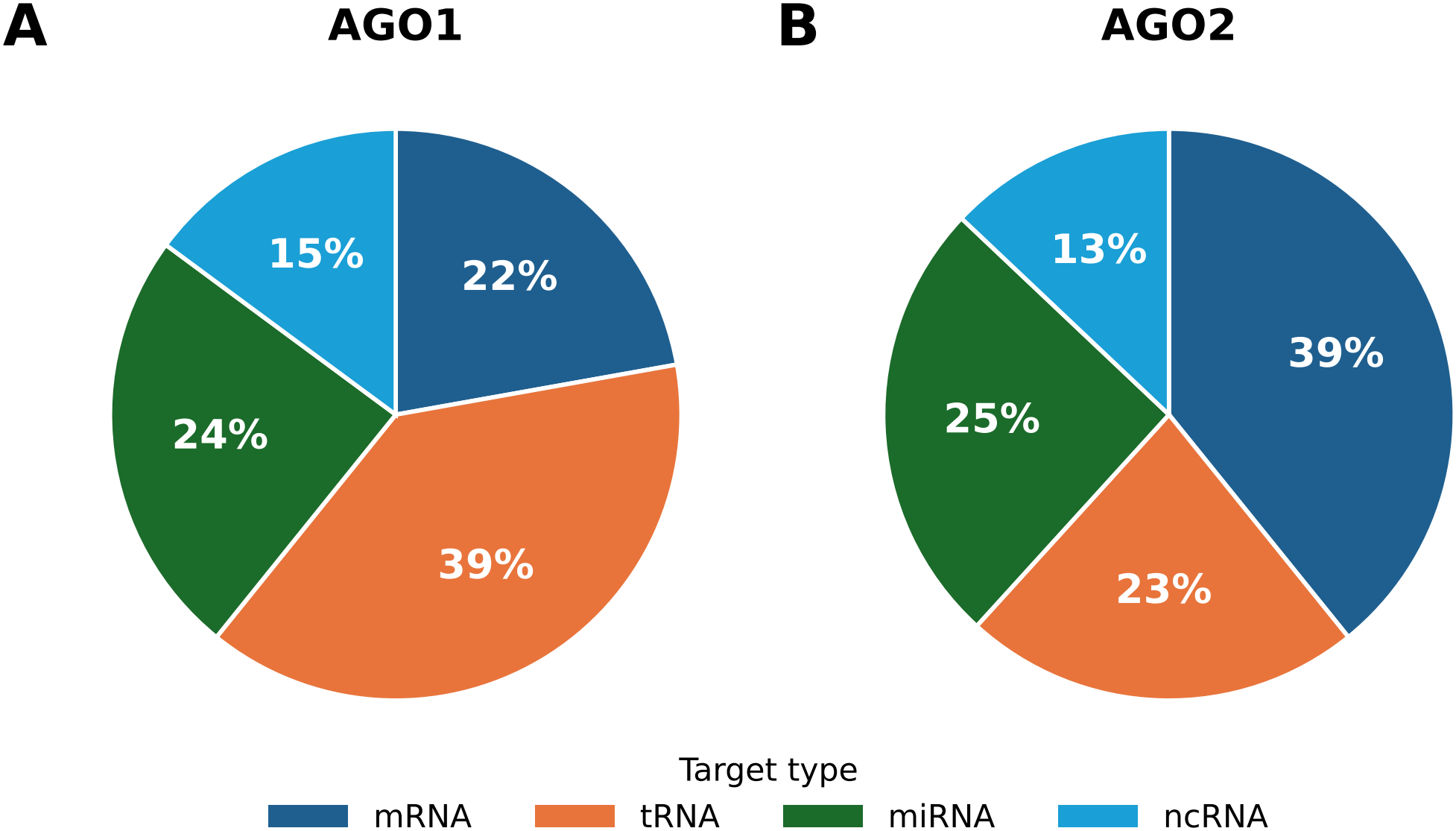
Distribution of rRF-targets associated with (A) AGO1 and (B) AGO2. Pie charts representing the percentage of various RNA species (mRNA, tRNA, miRNA, and ncRNA) identified as targets. Among rRF-target pairs supported by at least two UHs, tRNA is the largest target class in the AGO1 dataset, whereas mRNA is the largest in the AGO2 dataset.

Most CLASH rRFs ranged from 16 to 25 nt in length, with the most frequent rRF length being 20 nt in AGO1 and 19 nt in AGO2 (Figure 2A and C). Although both paralogs mainly showed the typical ∼20-nt size of AGO-protected small RNAs, AGO2 showed a more distinct presence of longer fragments exceeding 40 nucleotides. This broader length range in AGO2 could indicate a different loading process or that AGO2 preferentially retains longer fragments compared to AGO1 (Dueck et al. 2012; Juvvuna et al. 2012), or it could result from the shorter RNase digestion time used for the AGO2 libraries. Overall, the size distributions were much more similar compared to other known AGO-IP samples for the two paralogs (see more in the Discussion).

**Figure 2.**
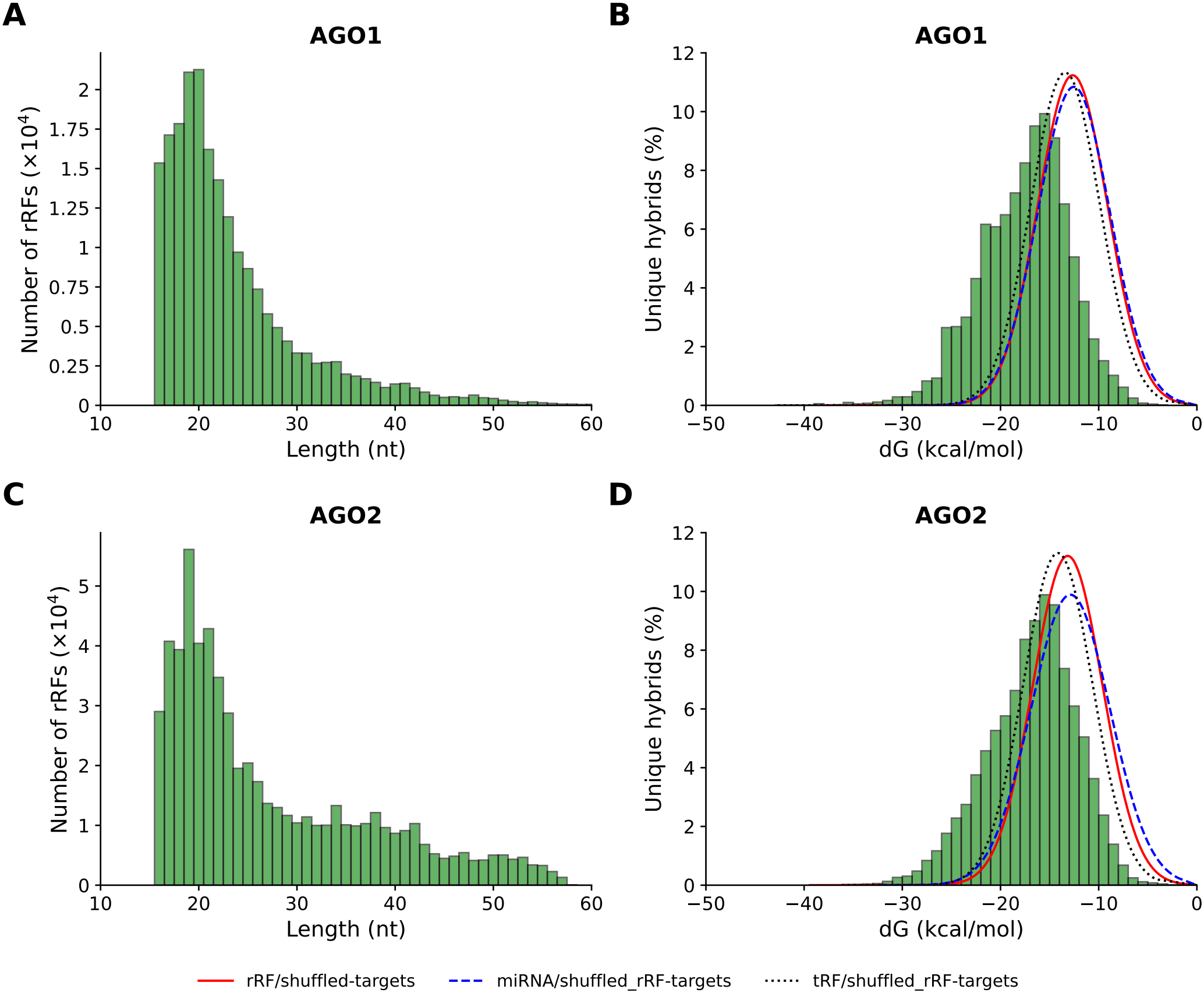
Characteristics of rRFs (AGO1 – A and B; AGO2 – C and D). (A) and (C) Distribution of lengths for all rRFs identified from chimeras supported by at least two UHs. All rRFs here denote rRFs paired with all target groups, including mRNA. (B) and (D) MFE distributions of shuffled rRF-target pairs (red solid line), as well as miRNAs (blue dashed line) or tRFs (black dotted line) artificially paired with rRF targets, serving as randomized controls. Green histograms: MFE distributions of observed non-redundant rRF-target pairs show their significantly stronger interactions.

If the observed rRF–mRNA chimeras arose through nonspecific capture or random ligation, observed pairs would not be expected to hybridize more strongly than randomly reassigned guide–target pairs. We evaluated this in both datasets by comparing the minimum free energy (MFE) of observed rRF-target pairs with that of randomized controls, calculated using RNAhybrid (Krüger and Rehmsmeier 2006), following our earlier approach (Guan and Grigoriev 2021). In both datasets, observed rRF-target pairs had significantly lower predicted MFE than shuffled random guide-target pairs (miRNA or tRF) and shuffled rRF-target pairs (P < 1E–16, two-tailed Student’s t-test; Figure 2B and D), consistent with sequence-specific pairing rather than random ligation. Thus, both datasets, the AGO2 and re-analyzed with stringent conditions AGO1, confirm our earlier findings (Guan and Grigoriev 2021).

### AGO-loaded rRFs predominantly arise from the mature rRNA

Our analysis of rRF profiles across the 45S pre-rRNA precursor identified clear patterns of their origin (Figure 3). AGO1 and AGO2 rRFs exhibit comparable, nearly indistinguishable fragment-localization profiles, mainly originating in the 18S region of the precursor. We observed 58.3% of AGO1 rRFs and 50.2% of AGO2 rRFs arising from the 18S, outnumbering other mature rRNAs. 28S followed, with 34.8% and 37.1% of rRFs for AGO1 and AGO2, while ETS (External) and ITS (Internal Transcribed Spacer) regions hosted 3.8% of all AGO1 and 6.7% of all AGO2 rRFs, respectively. rRFs overlapping annotated human expansion segments (ES) by at least 10 nt were scarce, with almost none detected in ES27L, the largest human ES (Figure 3). These results agree with our earlier findings, indicating that AGO-associated rRFs are produced from core rRNA regions (Guan and Grigoriev 2021), although the similarity between the AGO datasets is striking (and much higher than for known AGO-IP samples for the two paralogs as detailed in the Discussion).

**Figure 3.**
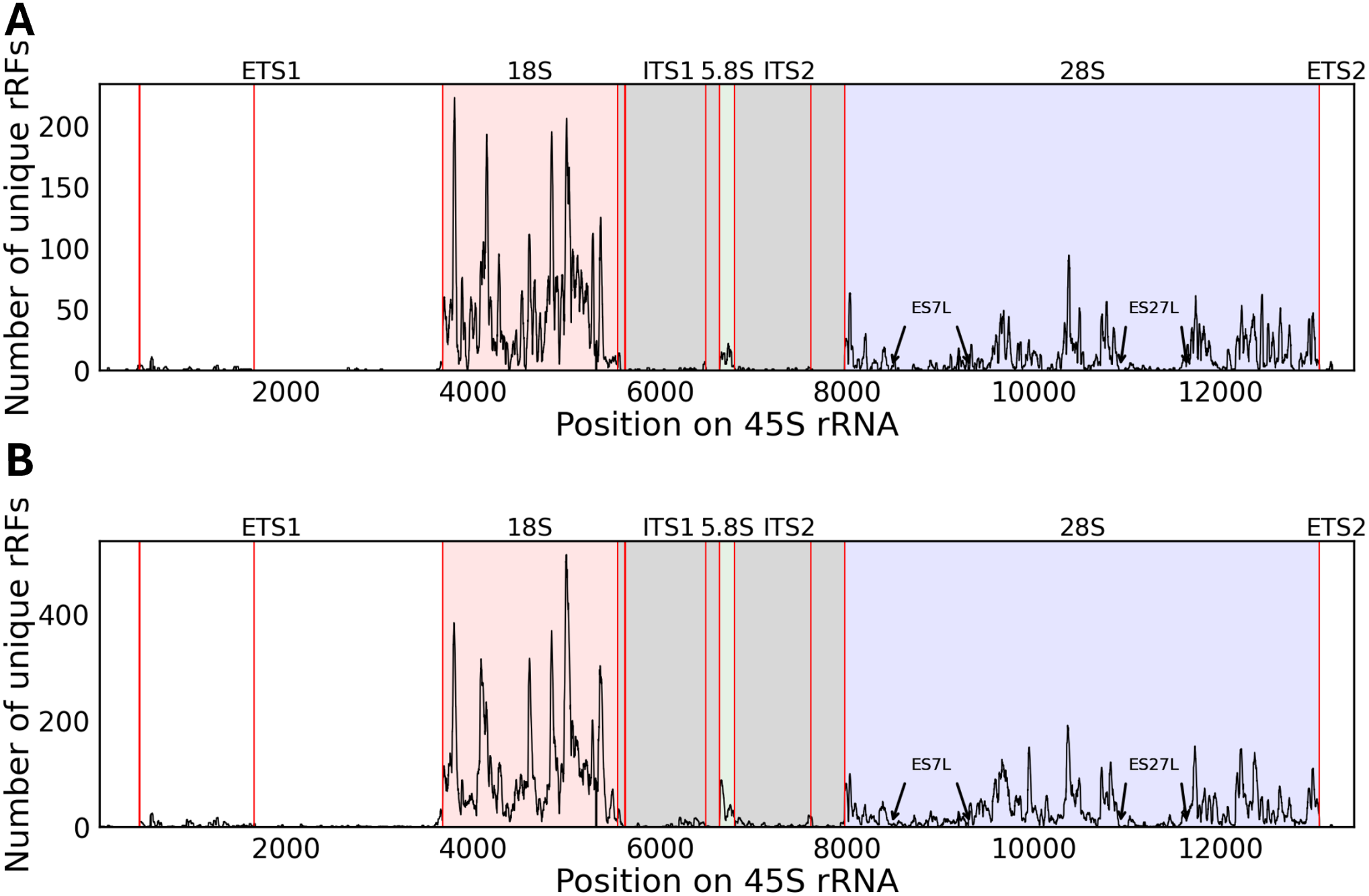
Fragment localization of unique CLASH rRFs (A) AGO1; (B) AGO2 originating from multiple regions across 45S pre-rRNA. The number of identified rRFs covering each nucleotide of the 45S pre-rRNA (GenBank U13369.1) is plotted along its length. Pale red, green, and blue boxes represent the 18S, 5.8S, and 28S mature rRNAs, respectively. Gray boxes indicate the ITS domains. Red vertical lines mark the known pre-rRNA processing (endonucleolytic cleavage) sites. Arrows show the boundaries of the two largest ES in 28S rRNAs, which are absent from E. coli and present in humans.

In addition to the nuclear-encoded rRNAs, we identified rRFs originating from mitochondrial 12S and 16S rRNAs as well as from 5S rRNA. Although mitochondrial rRNAs are a well-recognized source of rRFs (Cherlin et al. 2020; Pliatsika et al. 2024), their presence in AGO-IP suggests that putative rRF-mediated regulatory mechanisms may operate in different cellular compartments across diverse RNA sources. rRFs were mapped to the five annotated 45S rDNA copies (RNA45SN1-5); however, these represent a small fraction of the several hundred genomic rDNA repeats sharing more than 98% sequence similarity. We detected rRFs predominantly from the mature rRNA regions, which are highly conserved across these copies. Hence most rRFs could not be assigned to a specific genomic locus. The recovery of rRFs from the same locations in both datasets suggests that the process that creates rRF termini is largely independent of the AGO protein that carries the fragment.

We then divided the rRFs into three subgroups (common to both datasets, AGO1-specific, and AGO2-specific), which showed the same localization profiles along the 45S rRNA precursor (Supplementary Figure S1). The next two sections compare these subgroups by the properties of their termini with respect to the rRNA structure and their sequence context.

### rRF boundaries are mostly found in single-stranded regions in the rRNA

We examined the boundaries of rRFs in rRNA in relation to its single- (SS) and double-stranded (DS) regions. rRF boundaries in both datasets predominantly fall into SS regions, while the DS/DS category was least frequent (Table 1). After excluding ES regions (with poorly defined secondary structures), we observed an even stronger preference for the 28S rRNA SS region. This suggests that rRF boundaries are distributed non-randomly throughout the mature rRNAs and indicates probable cleavage or endoribonuclease digestion in the less stable SS regions. All these trends are even stronger in common rRFs (Supplementary Table S1), supporting our earlier findings (Guan and Grigoriev 2021).

**Table 1:** Boundaries of rRFs in double-stranded (DS) or single-stranded (SS) regions of rRNA.

| **rRFs** | **rRNA type** | **5.8S** | **18S** | **28S** | **28S (excluding ES7L and ES27L)** | **5S** |
|---|---|---|---|---|---|---|
| **Boundary Type** | Number of DS nts/length | 82/157 | 908/1869 | 2082/5070 | 1738/3476 | 72/121 |
| **rRFs with both boundaries in the SS region** | Singles (Expected) | 22.82% | 26.44% | 34.73% | 25.00% | 16.40% |
|  | Singles (Observed) – AGO1 | 57.38%* | 33.95%* | 34.71% | 37.57%* | 26.53%<sup>#</sup> |
|  | Singles (Observed) – AGO2 | 40.65%* | 33.62%* | 38.16% | 42.02%* | 22.62%<sup>^</sup> |
| **rRFs with both boundaries in the DS region** | Doubles (Expected) | 27.28% | 23.60% | 16.86% | 25.00% | 35.41% |
|  | Doubles (Observed)-AGO1 | 4.92%* | 16.84%* | 17.61% | 16.67%* | 14.29%<sup>#</sup> |
|  | Doubles (Observed)-AGO2 | 10.97%* | 16.13%* | 16.03% | 15.29%* | 19.00%<sup>^</sup> |
| **rRFs with boundaries in the SS-DS region** | Singles-Doubles (Expected) | 49.90% | 49.96% | 48.41% | 50.00% | 48.19% |
|  | Singles-Doubles (Observed)-AGO1 | 37.70%* | 49.21%* | 47.68% | 45.76%* | 59.18%<sup>#</sup> |
|  | Singles-Doubles (Observed)-AGO2 | 48.39%* | 50.25%* | 45.81% | 42.69%* | 58.37%<sup>^</sup> |

\*Significant at P-value < 1E–16, <sup>#</sup>Significant at P-value= 0.0149, <sup>^</sup>Significant at P-value=7E-6 (Chi-square test goodness of fit, df=2). For each rRNA and dataset, the reported P-value is from one omnibus goodness-of-fit test across the three boundary categories; symbols do not denote separate category-wise tests.

### Nucleotide composition of the rRFs

To investigate the biogenesis and cleavage sites of rRFs, we analyzed the nucleotide composition of these regions and their flanking nucleotides in the rRNA (Table 2). In both AGO datasets, the first nucleotide of the rRF was most frequently adenosine (33.8% in AGO1, 34.7% in AGO2), but the nucleotide preceding it differed. G was the most frequently observed upstream nucleotide at the 5′ end of AGO1 rRFs, and AGO2 rRFs were predominantly cleaved after a pyrimidine (Upstream C+U, 70.8% versus 54.8% in AGO1). At the 3’ end, AGO1 rRFs showed a clear pyrimidine-adenosine (PyA) signature: C+U was 66% at the terminal nucleotide, and A was 31.9% in the downstream flank. AGO2 rRFs lacked this signature (terminal C+U 54.5%; downstream G 28% and A 26.4%). Notably, the common rRFs displayed the strongest signal for PyA cut on both ends (Table 2C); this closely aligns with the results from our earlier publication (Guan and Grigoriev 2021). We previously attributed this cleavage signature to a specificity shared by Angiogenin (ANG) and related RNase A family endoribonucleases, which cleave RNA at PyA, producing a 2′,3′-cyclic phosphate at the 3′ end. Notably, AGO1 and AGO2 rRFs differed in where the PyA signature occurred. AGO1 rRFs carried it at their 3′ end and were preceded by G at their 5′ boundary, whereas AGO2 rRFs carried it at their 5′ end. The same cleavage signature on both ends of common rRFs is most consistent with excision by two PyA cleavages. Additionally, the A-rich 5’ terminus is consistent with the known AGO preferences for A/U, mediated by nucleotide-specific interactions within the MID domain (Frank et al. 2010). This preference was similar in both datasets. In contrast, 3’ termini were enriched in guanosine for AGO2 (23.2% versus 13.4% in AGO1) and their downstream nucleotide choice was nearly uniform, whereas common rRFs retained the C/U terminus and the A-rich downstream flank (Table 2C).

**Table 2:** Nucleotide contents of analyzed RNAs.

|  | Position Type | Adenosine(%) | Guanosine(%) | Cytidine(%) | Uridine(%) |
|---|---|---|---|---|---|
| **A** | All rRF positions paired with mRNAs | 13.41 | 49.82 | 20.76 | 16.01 |
|  | All rRF positions unpaired with mRNAs | 23.2 | 30.37 | 22.36 | 24.07 |
|  | rRF 5′ end nucleotide | **33.81** | 19.34 | **24.63** | 22.22 |
|  | rRF 3′ end nucleotide | 20.31 | 13.36 | ***34.7*** | ***31.63*** |
|  | Upstream nucleotide flanking rRF | 9.95 | 35.21 | 28.48 | 26.36 |
|  | Downstream nucleotide flanking rRF | 31.85 | 26.15 | 24.56 | 17.42 |
| **B** | All rRF positions paired with mRNAs | 12.27 | 50.14 | 20.81 | 16.78 |
|  | All rRF positions unpaired with mRNAs | 23.24 | 30.66 | 22.85 | 23.25 |
|  | rRF 5′ end nucleotide | **34.68** | 21.41 | **22.98** | 20.93 |
|  | rRF 3′ end nucleotide | 22.22 | 23.24 | ***29.67*** | ***24.87*** |
|  | Upstream nucleotide flanking rRF | 13.48 | 15.73 | 37.75 | 33.02 |
|  | Downstream nucleotide flanking rRF | 26.41 | 28.00 | 25.80 | 19.79 |
| **C** | rRF 5′ end nucleotide | **41.19** | 17.27 | 19.91 | **21.64** |
|  | rRF 3′ end nucleotide | 19.79 | 12.04 | ***33.71*** | ***34.46*** |
|  | Upstream nucleotide flanking rRF | 8.33 | 16.55 | 36.02 | 39.1 |
|  | Downstream nucleotide flanking rRF | 35.22 | 24.55 | 23.21 | 17.02 |

Nucleotide compositions of guide rRFs in the regions paired or unpaired with target mRNAs and in the host rRNA genes. A- AGO1 rRFs targeting mRNA and B- AGO2 rRFs targeting mRNA (both A and B include dataset-specific and common rRFs); C- Common rRFs. Top 5′nts are shown in bold, and 3′nts in bold italics.

Since ANG-cut fragments retaining cyclic phosphate cannot be efficiently ligated to an adaptor or target, the cyclic-phosphate rRFs (cprRFs) recovered from stressed human cells serve as an independent indicator of this cleavage chemistry that can be compared with the rRFs captured in the two AGO CLASH experiments (Shigematsu and Kirino 2020). As in our earlier analysis, cprRFs were markedly depleted in the ES (19.3% of 28S cprRF boundaries, compared with an expected 53.2%) and biased toward SS regions, similar to the CLASH rRFs observed in both datasets, and they exhibited a strong cleavage PyA preference. A CLASH rRF was considered as matching both borders if at least one cprRF read had identical 5′ and 3′ ends. A single border match required a cyclic-phosphate rRF read with either the same 5′ end or the same 3′ end. We identified at least one cprRF that shared an exact border with >97% of CLASH rRFs, except for rRFs derived from 5S rRNA. Notably, cprRFs matching both borders were most prevalent among common rRFs (86.1% and 98% among shared motif-containing rRFs, except for the ETS2-derived rRF motifs, see the Motif section below), compared with dataset-specific rRFs (75% for AGO1 and 64.7% for AGO2). Additionally, dataset-specific rRFs containing binding motifs (100% in AGO1 and 98.5% in AGO2) also had cprRF reads matching at least one border, suggesting a possible mechanism and non-randomness. The AGO-loaded rRFs boundary compositions are consistent with cleavage by RNase A-family enzymes. Their recurrence across datasets and alignment with independently observed cprRF boundaries strengthen this interpretation, but do not identify the responsible nuclease or rule out contributions from CLASH digestion and end processing.

### RNA partner classes and chimera orientations

We classified rRFs based on their target types and forward/reverse orientation (Table 3). We identified 414,524 unique rRF-target hybrids (380,394 unique pairs) from AGO1-IP, and 723,332 UHs (501,234 unique pairs) from AGO2-IP. Before filtering, mRNAs were the largest target class for both paralogs (39.2% of AGO1 and 40.7% of AGO2), followed by tRNAs, miRNAs, and other ncRNAs. The 2UH filter retained 83.9% of AGO2 hybrids and 50.3% of AGO1 hybrids. These retention rates are not directly comparable because the datasets differ in deduplication and support definitions. Their difference cannot be attributed only to the absence of UMIs in AGO1 and is affected by other library parameters. The difference was largest for the mRNA targets (80.8% versus 28.5%). As a result, tRNA targets, rather than mRNAs, were the largest class among AGO1 2UH hybrids (Figure 1).

**Table 3:** Numbers of interactions between rRFs and different target types.

|  |  | **AGO1** |  | **AGO2** |  |
|  |  | **UHs** | **≥2 UHs support** | **UHs** | **≥2 UHs support** |
|---|---|---|---|---|---|
| **A** | **mRNA** | 162,670 (158,017) | 46,281 (38,424) | 294,516 (252,417) | 237,893 (195,826) |
|  | **tRF** | 112,251 (98,940) | 80,496 (65,457) | 155,204 (89,456) | 136,941 (71,283) |
|  | **miRNA** | 73,587 (60,733) | 50,715 (35,954) | 166,677 (70,752) | 153,589 (57,702) |
|  | **ncRNA** | 66,016 (62,704) | 31,026 (26,548) | 106,935 (88,609) | 78,579 (60,286) |
|  | **Total** | 414,524 (380,394) | 208,518 (166,383) | 723,332 (501,234) | 607,002 (385,097) |
| **B** | **mRNA** | 78,020 (75,857) | 26,321 (22,523) | 202,801 (171,796) | 173,886 (142,900) |
|  | **tRF** | 55,633 (50,925) | 41,475 (35,905) | 61,261 (42,680) | 54,008 (35,479) |
|  | **miRNA** | 38,970 (32,654) | 27,227 (19,715) | 88,548 (41,102) | 81,787 (34,377) |
|  | **ncRNA** | 27,595 (26,551) | 12,043 (10,438) | 70,456 (59,187) | 53,550 (42,313) |
|  | **Total** | 200,218 (185,987) | 107,066 (88,581) | 423,066 (314,765) | 363,231 (255,069) |
| **C** | **mRNA** | 84,698 (82,236) | 19,143 (15,063) | 91,715 (80,691) | 63,779 (52,763) |
|  | **tRF** | 57,990 (49,667) | 37,845 (28,468) | 93,943 (47,657) | 82,143 (35,898) |
|  | **miRNA** | 35,661 (29,382) | 23,070 (15,951) | 78,129 (31,568) | 71,295 (24,735) |
|  | **ncRNA** | 38,518 (36,303) | 18,149 (15,289) | 36,479 (29,513) | 24,728 (17,765) |
|  | **Total** | 216,867 (197,588) | 98,207 (74,771) | 300,266 (189,429) | 241,945 (131,161) |

Numbers in parentheses are unique rRF-target pairs, each denoting distinct rRF–target chimera sequences. (A) Union of forward and reverse pairs, (B) forward pairs, and (C) reverse pairs. Because some unique pairs appear in both B and C, their sum exceeds the value in A for UHs and pairs. Hybrids supported once in each orientation pass the threshold only in the union. The count in the ≥2UH support column outside the parentheses refers to the rRF-target unique hybrids that pass the 2UH filter and are retained for downstream analysis after all identified UHs in the UHs column to the left are considered for the corresponding rRF-target row.

The two datasets also exhibited differences in orientation. In AGO1, forward and reverse UH pairs were nearly balanced (200,218 versus 216,867), with tRFs constituting the largest supported class in both directions (38.7% forward, 38.5% reverse). In AGO2, forward hybrids outnumbered reverse hybrids (423,066 versus 300,266), mainly due to mRNA targets (2.2 times more in the forward orientation) and ncRNA targets (1.9 times more). Notably, tRF pairs showed the opposite bias (1.5-fold more frequent in reverse; 34% of supported reverse versus 14.9% of forward hybrids). Just as indicated in our previous analysis (Guan and Grigoriev 2021), rRF-tRF chimeras were predominantly associated with a few select tRFs (Supplementary Tables S2 and S3). Notably, AspGTC fragments emerged as the most common partners in both orientations and across both datasets, primarily pairing with rRFs from the 18S, 1593-1622 region. miRNA pairings were similarly enriched for specific rRF hotspots (Supplementary Tables S2 and S3). In the forward orientation, miR-92a paired mainly with nearly identical rRFs originating from the 18S, 1438-1464 region, such as 18S-1446-1463 (rRF is denoted by the host rRNA-start-end positions), representing the most frequent forward pair in both datasets. In the reverse orientation, miR-125 predominantly paired with multiple rRFs from the 18S, 1594-1618 region. These pairings were recurrent in AGO2 but more concentrated: the top 20 pairs accounted for 25.3% (forward) and 34.6% (reverse) of supported AGO2 rRF-miRNA hybrids, compared with 5.5% and 7.7% in AGO1. Additionally, AGO2 exhibited prominent pairs absent from the AGO1 top 20, notably miR-423 with rRFs from the 18S, 102-148 region (constituting 9.6% of forward hybrids). The datasets showed the greatest differences in reverse-orientation pairings, which may reflect the protocol differences described earlier as well as paralog preferences.

Because guide and target cannot be clearly assigned in guide–guide chimeras, we limit the analyses below to protein-coding targets. After 2UH filtering, 46,281 AGO1 rRF-mRNA hybrids and 237,893 AGO2 rRF-mRNA hybrids remained; high-confidence targets with strong support among them are defined in the Motifs section.

Across all rRF-mRNA UHs, we identified 34,206 unique rRFs for AGO1 and 31,874 for AGO2, with more than one-third (12,006 unique rRFs) present in both datasets. Of these, 6,484 unique AGO1 rRFs and 13,557 unique AGO2 rRFs passed the 2UH filter, with 2,542 rRFs common to both datasets. These common rRFs accounted for 28% and 43% of total rRF-mRNA UHs (after 2UH filter) in the AGO1 and AGO2 CLASH, respectively. In both datasets, rRFs most frequently targeted the 3’UTR (∼50% in AGO1 and 52.9% in AGO2), followed by the CDS and the 5’ UTR, with introns least frequently targeted (Figure 4). This preference for 3’ UTRs resembles the targeting pattern of miRNAs and agrees with our previous findings (Guan and Grigoriev 2021). Dataset-specific and common rRFs all showed similar distributions of mRNA target site preferences (Supplementary Figure S2).

**Figure 4.**
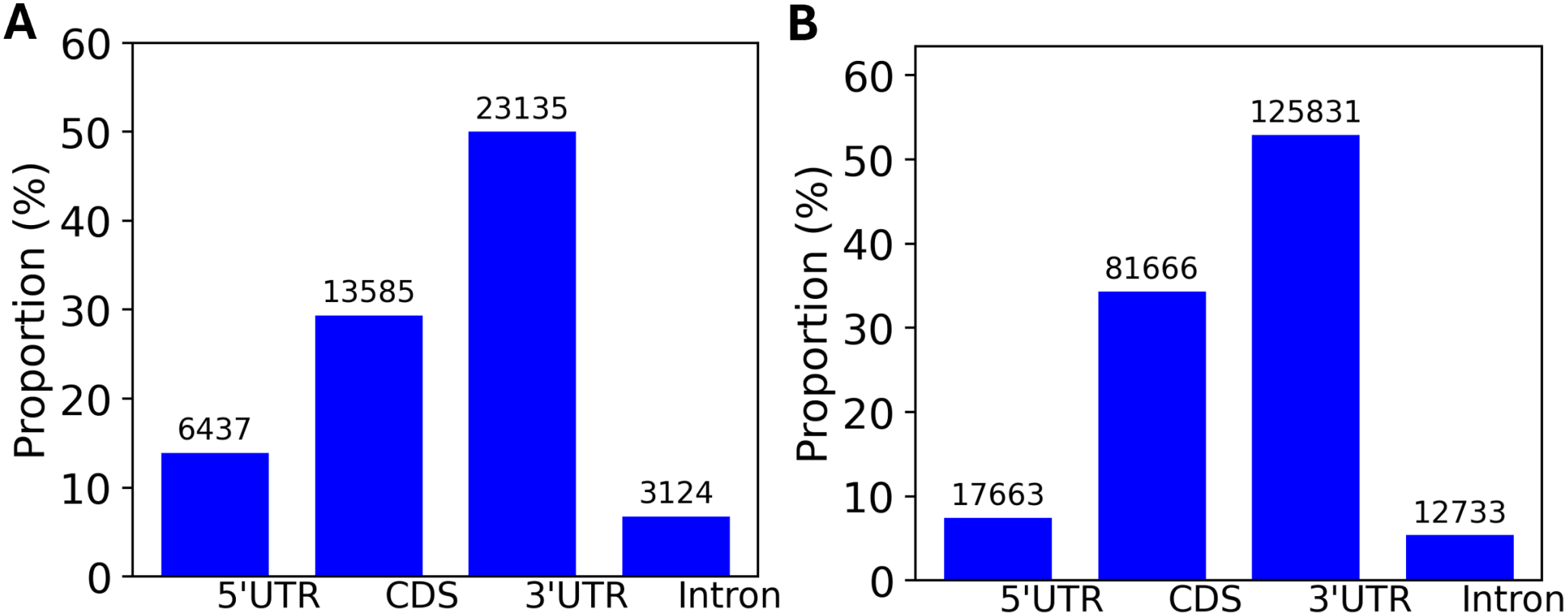
Distribution of putative (A) AGO1 and (B) AGO2 rRF–targeted mRNA regions from rRF-mRNA chimeras supported by at least two UHs.

### Motifs

We compiled target lists for each rRF, searched the targets for motifs, and matched each motif back to the rRF (see Methods). This was used (1) to test further if the pairs were non-random and (2) to compare AGO1 and AGO2 rRF isoforms. We included only rRFs with six or more targets and excluded potentially accidental and unrelated motifs that did not match back to the rRFs. Recurrent motifs support sequence-specific pairing, although they cannot by themselves exclude ligation or abundance biases. We observed numerous rRF instances lacking motifs, as they were targeting a single gene with all of their UHs (we required at least six) supporting the interaction (Supplementary Table S4). This suggests that the absence of a motif region does not inherently contradict an rRF-target interaction. However, motif finding across large numbers of targets allowed us to identify potential interaction sites within rRFs and provided strong evidence that rRF-target interaction is non-random.

We identified 197 motifs in AGO1 and 236 in AGO2 (Supplementary Table S5), significantly enriched in their respective target lists and matching the corresponding rRFs. These motifs were supported by 18,456 AGO1 rRF-mRNA UHs, and 78,437 AGO2 rRF-mRNA UHs and occurred in 3,412 and 4,050 unique target genes, respectively. The high-confidence target sets (see Methods) comprised 502 AGO1 and 2,867 AGO2 target genes. Of these, 96.8% (486 of 502) and 74.3% (2,129 of 2,867) carried a motif, compared with 51.1% and 40.7% of the remaining target genes. We compared these motifs with those from our earlier work with AGO1 (Guan and Grigoriev 2021), although the current study employed stricter criteria for filtering hybrids in the search for motifs. While certain targets were reclassified in the T2T analysis relative to hg38, most of earlier rRFs with motifs present in hg38 were preserved. 97% of the rRF-containing motifs identified in this study were present in the hg38 version, with ∼20% of motifs sharing the same start and end positions in the rRF sequence.

In both datasets, we observed the same rRFs pairing in independent chimeras with multiple overlapping subsequences of the same target, suggesting these interactions are unlikely to be experimental artifacts. We also found many cases of different targets in AGO2 and AGO1 CLASH for the same rRF, thus the motifs were also different. Yet 99 shared rRFs contained motifs in both datasets, representing 50.3% of AGO1 and 41.9% of AGO2 motif-containing rRFs. These 99 rRFs derived from 18S (n = 82), 28S (n = 15), and ETS2 (n = 2), and their motif positions along the fragment were highly concordant between the datasets.

Pairwise comparison of AGO1 and AGO2 motifs on the 99 shared rRF guides identified motif pairs with shared sequences. Of the 99 pairs, 98 overlapped by at least 1 nt with the corresponding rRF motif in the other dataset, while 77 had start positions that coincided within 0-2 nt. Among these 77 pairs, the motif starts coincided exactly in 28 and fell within 1-2 nt in 49 pairs. The mean reciprocal overlap of the motif intervals was 0.75, substantially higher than the 0.52 expected if intervals of the same width were placed at random along the same fragments (permutation test, p = 0.0002). The motif consensus sequences were similar, but not identical, between the datasets, and only a subset of these 99 rRFs shared targets. Of the 77 motif pairs, 60 had at least 75% overlap between their motif intervals (mean interval Jaccard index = 0.87). Among these 60 motif pairs, 35 had compatible AGO1 and AGO2 motif sequences on the same rRF. These pairs exhibited an average overlap of ∼41% identical motif positions, with at least 90% of the overlapping positions containing the motif sequences with similar nucleotide bitscore patterns. This suggests that the same positions in rRFs appear to be involved in binding targets in both datasets. For a compact view, we represented all motifs as 60 rRFs clusters containing one or more overlapping rRFs (>40%) nested within each cluster (Supplementary Figure S3). Of the 99 shared rRFs with motifs, 84 had at least one common target, and often many more, with up to 78 targets for rRF:18S-1598-1616. 15 shared rRFs had none, thus their motifs were derived independently yet indicated highly overlapping binding regions. These examples could reflect paralog-associated target selection, differences in sampling depth, or protocol details.

### Comparison with human AGO 1-4 and mouse Ago2 PAR-CLIP data

We analyzed the AGO1-4 PAR-CLIP datasets from HEK293 cells (Hafner et al. 2010) and successfully detected rRFs. A PAR-CLIP experiment shows a change from 4-thiouridine-modified residues to cytidines at crosslinking sites where RNA-binding proteins interact with RNAs. In this model, sRNAs that specifically bind to their intended targets are expected to be less prevalent or depleted at AGO protein crosslinking sites, predicting positional separation between motif information and dominant T→C conversion sites (Hafner et al. 2010; Kumar et al. 2014).

We integrated the data from separate experiments and compared the T→C conversion patterns from PAR-CLIP with the rRF motifs from CLASH. We aligned all motifs, setting the most frequent T→C site for each as position 0. We plotted the cumulative information from all rRF motifs by stacking bit scores for each position (Figure 5A). Similarly, when we plotted the cumulative fraction of target nucleotides hybridizing to each motif position using the same alignments, we observed a similar curve, with a central valley indicating decreased target binding (and also a lower contribution to a motif) at the conversion site for rRFs (Figure 5B).

**Figure 5.**
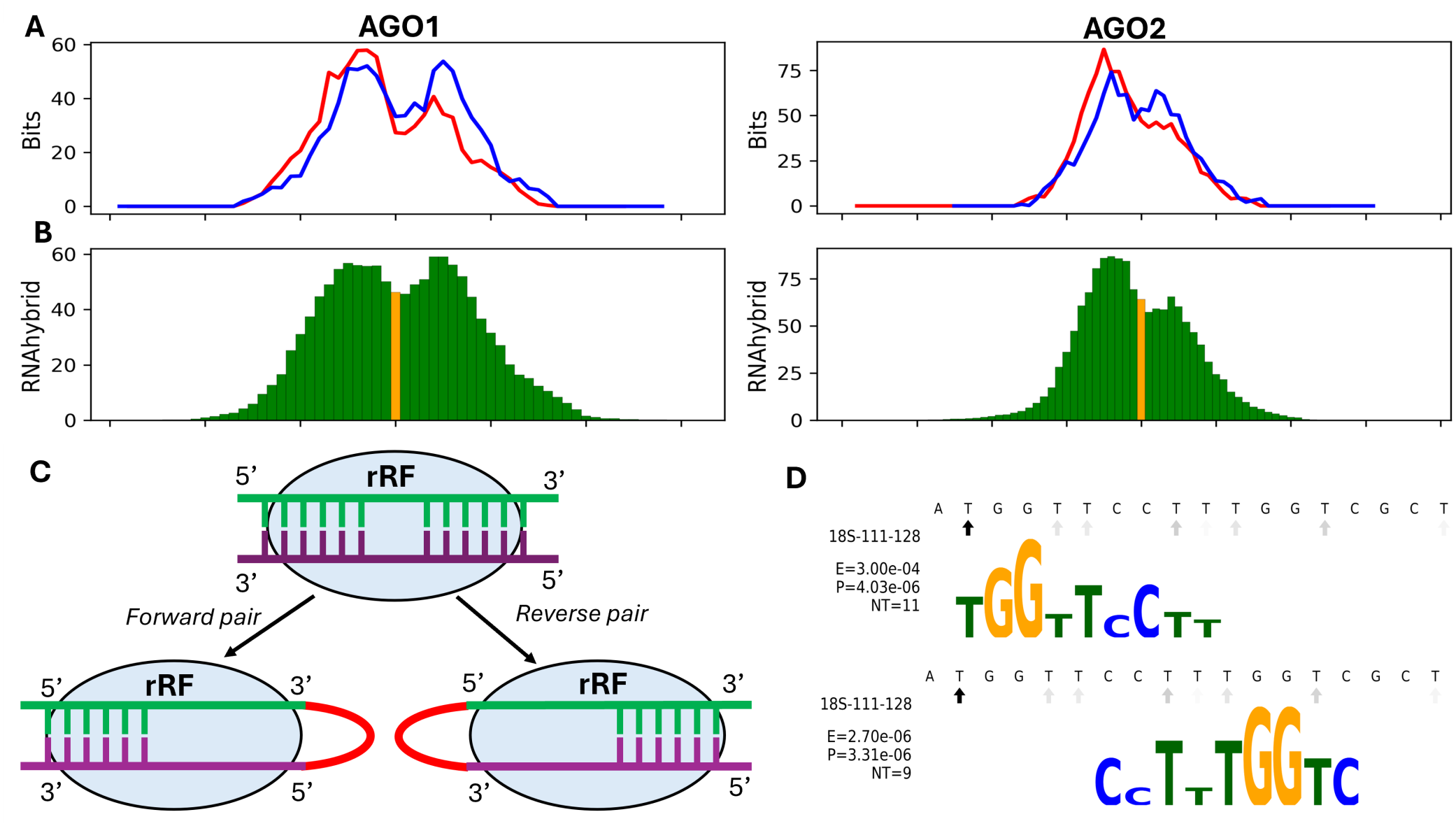
Positions of T→C conversion sites align with predicted interaction motifs, AGO1 rRFs (left) and AGO2 rRFs (right). (A) Cumulative bit scores and (B) hybridization frequencies are shown relative to the conversion sites in human PAR-CLIP data. In (A), the red line indicates the motifs identified in the forward orientation, while the blue line shows those identified in the reverse orientation; in (B), the green histogram shows the motifs identified from both orientations. (C) A model describing how Ago-crosslinking and target-binding results may relate to the observed asymmetries of rRF and target pairs and their motifs. (D) Motifs found for 18S-111-128 rRF in the forward (top) and reverse (bottom) chimeras, annotated with the e-value and p-value from MEME and FIMO, respectively. Arrows indicate AGO-crosslinking sites (darkest = most frequent).

AGO1 motifs displayed a bimodal distribution surrounding the AGO crosslinking site, with the most frequent conversion sites occurring 3–5 nucleotides upstream and 4–6 nucleotides downstream of the most conserved motif position in both panels (Figure 5A and B). This separation is analogous to the 5–6 nucleotide distance previously reported for tRFs (Guan et al. 2021). In that study, we proposed a simple model to account for the observed asymmetry in motif location for the CLASH forward/reverse hybrids. This model posits that the orientation of the chimera indicates which terminus of the AGO-loaded guide was bound to the target during ligation. This model is based on structural observations showing that AGO2-miRNA pairing with its target is disrupted at guide positions 9-12, beyond the seed region, which also coincides with AGO crosslinking to tRFs (Kumar et al. 2014; Fabian 2019; Sheu-Gruttadauria et al. 2019; Guan et al. 2021). Additional pairing occurs in the downstream ‘supplementary chamber’ of AGO2 (Fabian 2019; Sheu-Gruttadauria et al. 2019). According to this model, a tRF with a higher motif bitscore (indicating a stronger motif, derived from numerous mRNA targets) upstream of its AGO crosslinking site leaves its 3′ end target-unbound, potentially making it more available for subsequent CLASH ligation and leading to more forward chimeras. Conversely, a higher bitscore downstream of the crosslinking site would result in more reverse chimeras (Guan et al. 2021).

To clarify the observed asymmetry in the rRF-target chimeras across the two orientations and to test whether the binding model proposed for tRFs (Guan et al. 2021) also applies to rRFs, we classified each motif-containing rRF peak (forward, red; reverse, blue in Figure 5A) as lying upstream or downstream of the dominant T→C conversion site in the same rRF. The model predicts that forward and reverse motifs are displaced in opposite directions relative to the crosslinking site, rather than that any individual orientation is displaced in absolute terms. We conducted the statistical test as described in the Methods. In AGO1, tests were conducted on 80 forward and 84 reverse motifs distributed across 45 rRF clusters. Motif mass relative to the AGO crosslinking site differed between the two orientations, as shown by their motif curves (D_sq p-value = 0.03). The two centers of mass differed by +1.90 nucleotides, consistent with the predicted model and statistically significant (D_si p-value = 0.014, Supplementary Figure S4). The bootstrap 95% CI ranged from 0.3 to 3.62, suggesting that the displacement is unlikely to have arisen by chance but is not precisely estimated. For AGO2, 105 forward and 94 reverse motifs, distributed across 58 rRF clusters, were evaluated using the same metrics. The motif mass distribution did not differ detectably between the two orientations (D_sq p-value = 0.18). However, the center of mass between the two orientations shifted by +1.25 nt, within ∼0.7 nt of AGO1 and in the same direction, although this result did not reach significance (D_si p-value = 0.07, Supplementary Figure S4). The 95% bootstrap CI for AGO2 (−0.34 to +3.3 nt) was slightly wider than that for AGO1 (0.3 to 3.62 nt), despite the larger number of AGO2 motifs and clusters, suggesting greater heterogeneity among AGO2 motifs. The AGO2 shift also could not be demonstrated to be negligible: its CI extended beyond even the widest equivalence margin tested (±1.90 nt, equal to the AGO1 shift). Therefore, the AGO2 data are directionally consistent with the model and with the AGO1 effect size but do not support it significantly; they are inconclusive rather than contradictory, and the weaker signal may reflect greater motif heterogeneity or protocol differences that affect ligation orientation.

Previously, we compared human AGO1 CLASH with murine Ago2 PAR-CLIP datasets from mESCs and C2C12 myocytes (Sarshad et al. 2018) to find common rRFs and detected such rRFs in similar amounts in both cytoplasmic and nuclear fraction in the mouse (Guan and Grigoriev 2021). Now with rRFs characterized for both AGO datasets and a more stringent 2UH filter, we found that their frequent length to be comparable to that of mouse rRFs (Supplementary Figure S5A) and the cross-linking patterns of mouse rRFs to closely match those observed in humans for both AGO1 and AGO2 (Supplementary Figure S6). The intersection patterns of mouse rRFs with human motif groups (colored boxes in Figure 6) identified in both AGO1 and AGO2 datasets are comparable between nuclear and cytoplasmic samples in mouse (Supplementary Figure S5B-C). Thus, most of the rRFs (and possibly AGO-rRF complexes) are localized within both the cytoplasm and nucleus, at least in these mouse cells. The latter would put them away from translating ribosomes, further arguing against random breakage and supporting a large-scale cellular process. Furthermore, mouse rRFs are diminished in the mammalian ES, corroborating our prior findings regarding CLASH rRFs (Figure 6) (Sarshad et al. 2018; Guan and Grigoriev 2021). Consistent with this, AGO-loaded rRFs may target mRNA transcripts in the nucleus, as does the AGO2-miRNA RISC, reported to interact with components such as CCR4-NOT and TNRC6 to target nuclear mRNA in mouse cells (Sarshad et al. 2018).

**Figure 6.**
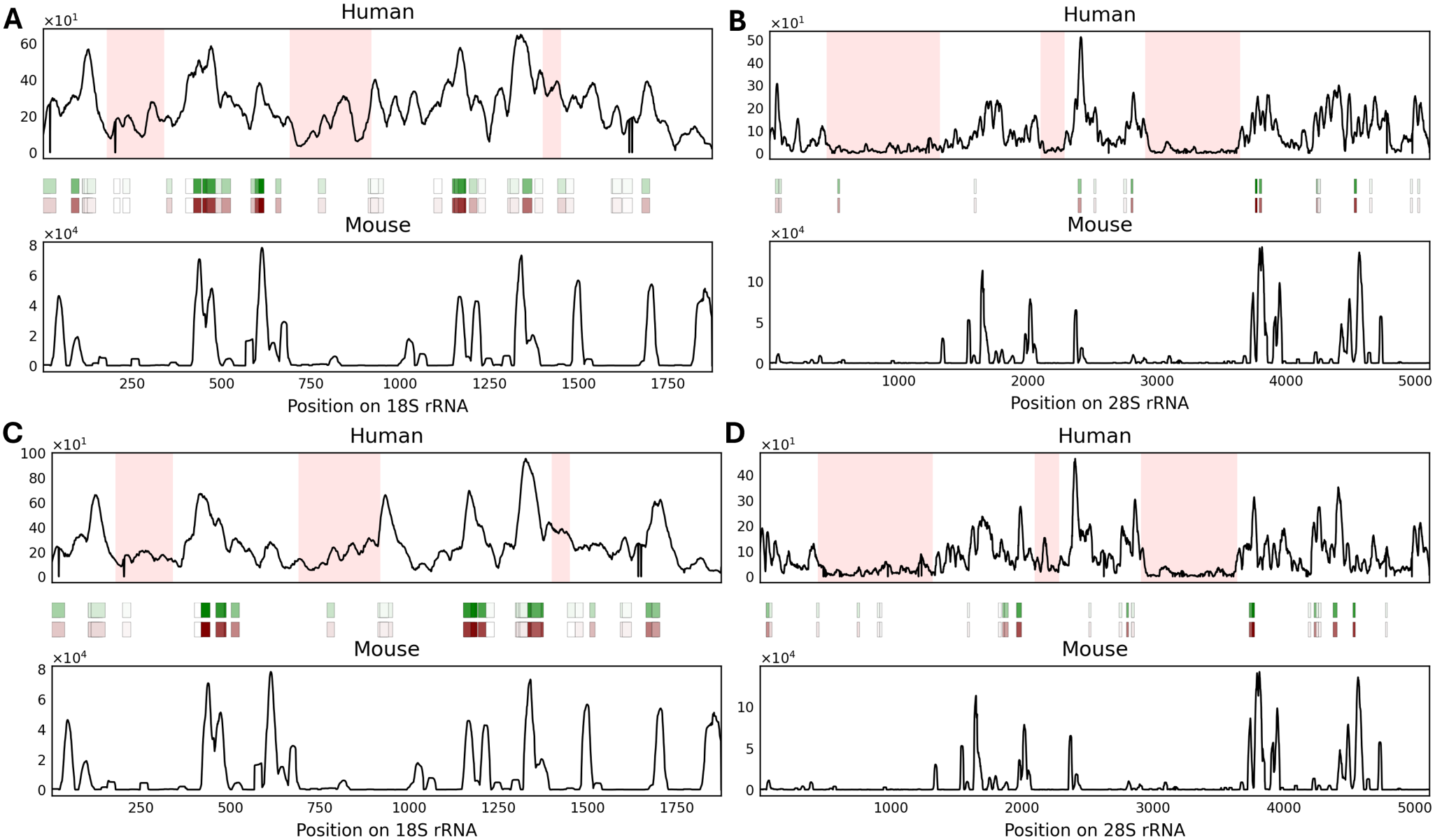
Origin of AGO1 (A and B) and AGO2 (C and D) unique rRFs targeting protein-coding genes on (A and C) 18S rRNA and (B and D) 28S rRNA. Each panel shows rRFs identified in the respective human AGO CLASH dataset (top) and mouse AGO2 PAR-CLIP dataset (bottom), with rRF RPM plotted on the y-axis. Pale red areas indicate large human ES, including (from left to right): ES3S, ES6S, and ES9S in 18S, as well as ES7L, ES15L, and ES27L in 28S. Color intensity reflects the geometric mean of the frequencies of human rRFs and their corresponding mouse rRFs detected in the cytoplasm (green) or nucleus (red).

### Characterization of the protein coding targets

In CLASH hybrids, we observed many mRNAs targeted by rRFs, with varying levels of support for forward and reverse pairs (Table 3). After 2UH filtering, we identified 6,231 and 7,581 unique target genes for AGO1 and AGO2 rRFs, of which about 4,543 targets (72.9% of AGO1 targets and 59.9% of AGO2 targets) were common, although the rRF targeting differed between datasets. Only 246 common rRFs (9.7%) targeted a shared gene between the datasets (335 genes). Requiring the same gene target region reduced this to 225 rRFs covering 304 genes. We also identified 310 identical guide-target UHs across the datasets.

Among rRFs associated with a single protein-coding target gene across all their UHs (Supplementary Table S4), 28 genes were represented in both datasets, but none was paired with the same rRF in both. For example, H2AC18, H3C14, and H1-2, which are among the frequently targeted genes in Supplementary Tables S2 and S3, were linked to distinct rRFs in the two datasets. *H2AC18*, a key nucleosome component involved in DNA packaging into chromatin, was the most frequently targeted gene in the forward orientation by both groups. In the reverse orientation, the most common target for AGO1 rRFs was *H1-2*, whereas AGO2 rRFs mostly targeted *OBSCN*. Histone proteins were among the primary target groups, appearing in the top 10, consistent with our earlier findings (Guan and Grigoriev 2021). We also observed that some gene names, mainly histone proteins, were replaced with their aliases (e.g., *HIST2H2AA3* is listed as *H2AC18* in the Ensembl T2T annotation).

We analyzed the intra-molecular secondary structures of rRF targets using in vivo click-selective 2′-hydroxyl acylation and profiling (icSHAPE) data from the cytoplasm of HEK293 cells (Sun et al. 2019). All target genes with motifs were aligned so that the motif start positions align and are marked as zero on the x-axis. We then plotted the average icSHAPE scores at each position across these genes. The genes were divided into two categories: targeted by rRFs in DS (s < 0.5, indicated by the blue line in Figure 7) and SS regions (s ≥ 0.5, shown in red).

**Figure 7.**
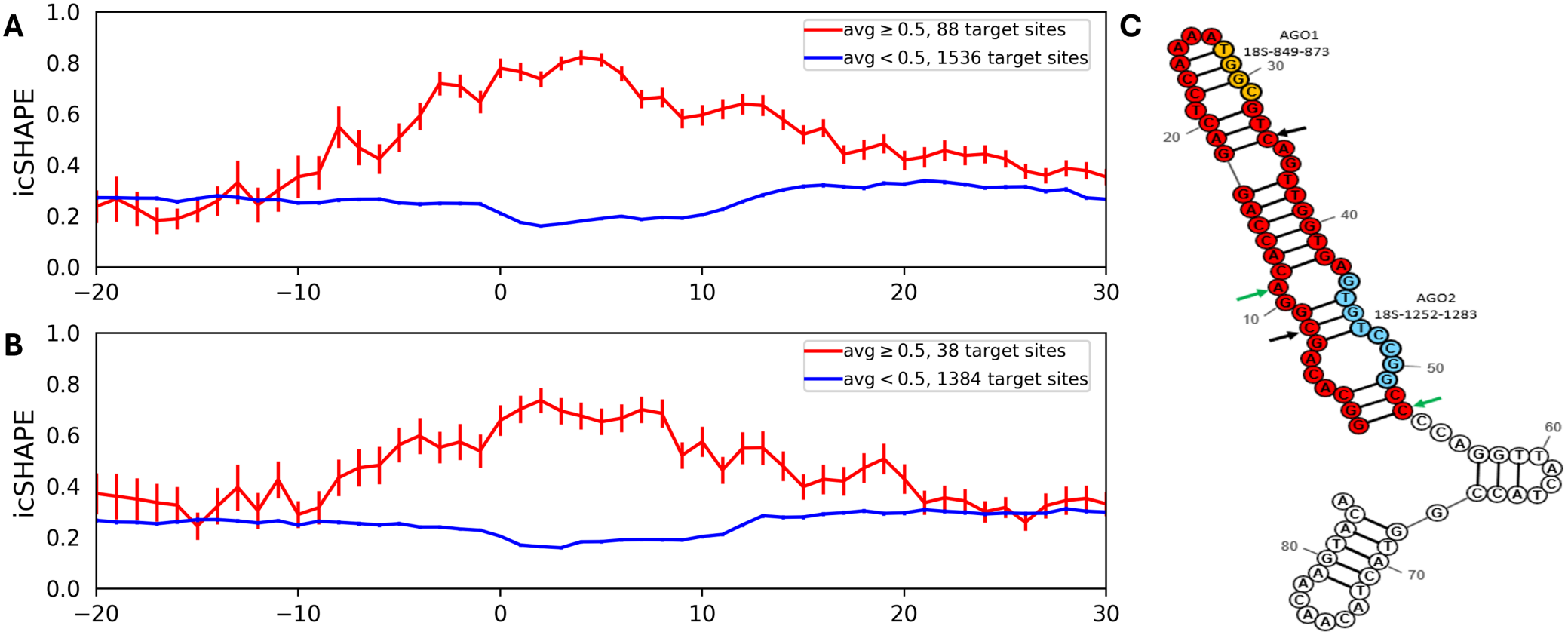
Secondary structure of rRF target sites includes only the motif-containing target sequences from the unique rRF-target pairs (A) AGO1 rRF; (B) AGO2 rRF. The x-axis shows the relative position to the motif, with 0 indicating the motif start in the target sequences. The y-axis shows the averaged icSHAPE score, ranging from 0 (low reactivity) to 1 (high reactivity), with SEM error bars. Targets are divided into two groups based on the average icSHAPE scores over the motif region: scores below 0.5 (blue line; favoring double-strandedness) and scores not below 0.5 (red line; favoring single-strandedness). Profiles show the mean reactivity around motif starts for sites assigned to each group/reactivity category. (C) Predicted secondary structure of the entire ATP5MF mRNA, with double-stranded hairpin (red) containing candidate pairing sites for two AGO-associated rRFs. Arrows mark the boundaries of the target sequences found by CLASH: black for AGO1 (rRF:18S-849-873; MFE=-9.5 kcal/mol) and green for AGO2 (rRF:18S-1252-1283; MFE=-20.5 kcal/mol). The AGO1 target spans the 5′ UTR through the start codon, where its binding is shown in orange. Within the AGO2 target, the rRF binding site (blue) lies in the CDS.

Both lines reached their extreme icSHAPE values across the motif region relative to the flanking sequence, suggesting that interactions occur in regions with notable structural differences. These structures showed a clear low reactivity (DS region) preference for target motifs where icSHAPE data were available: nearly 94.5% (1536/1624) of the binding motif sites for AGO1 and about 97% (1384/1422) for AGO2. These proportions agree with our earlier findings (Guan and Grigoriev 2021), and the small fraction of these target sites in the SS regions suggests that other mechanisms may also be involved in rRF-mediated gene targeting. Notably, if one projects the target coordinates of the strongest signal of deviation from average icSHAPE for both DS and SS curves back to rRFs, these will coincide with the miRNA-like positions 2-8 nt.

We previously described illustrative cases of potential targeting of DS regions by rRFs (Guan and Grigoriev 2021). For example, rRFs 18S-1119-1140 and 18S-1100-1116 were found in AGO1 CLASH chimeras with the same 3’UTR interval of RPS28 reported as a target (with a demonstrated phenotype and mechanism of aiding its translation) of the LeuCAG tRF (Kim et al. 2017). Both rRFs come from the 18S ES7S hairpin and are partially complementary. Thus, they may bind to that interval or its antisense region in *RPS28*. This tempted us to speculate about a potentially similar mechanism or putative synergistic/antagonistic effects of the tRF and the two rRFs on the *RPS28*, and to show another case of a possible hairpin target in *RPL41* (Guan and Grigoriev 2021). Extending such mechanism illustration/hypothesis in the current study, we provide another example, where two 18S-derived rRFs (one from each dataset) potentially target a hairpin region of *ATP5MF* mRNA (Figure 7C).

## Discussion

Here, we applied one computational pipeline to two published CLASH datasets, AGO1-IP (Helwak et al. 2013) and AGO2-IP (Hejret et al. 2023), both generated in HEK293 cells, to compare the rRF-target chimeras associated with each paralog. Since these datasets originated from separate experiments, differences in AGO identity are confounded with variations in library preparation (including RNase digestion time, denaturing purification of RNPs, and UMI-based deduplication), sequencing depth, experimental batch, etc. Consequently, we interpret this analysis as a cross-dataset comparison that generates hypotheses about paralog-associated selection of rRFs, rather than as a direct test of such selection.

Given these differences, we decided to focus on the most reliable subsets of data and significantly increased the stringency of extracting rRF-target pairs from the data, using two independent chimeras for each pair. After such filtering, the AGO2 dataset had approximately five times as many supported rRF-mRNA hybrids as the AGO1 dataset, which was heavily depleted by our 2UH filter. Thus, low-abundance fragments are more likely to be detected only in the deeper dataset, but common rRFs would be more representative of the rRF repertoires in HEK293 cells and will less likely be experimental noise. Based on these common rRFs and their shared properties, our findings suggest a separation between the biogenesis of rRFs and their subsequent utilization by AGO. Features related to biogenesis were most pronounced in these common rRFs (PyA cleavage signature and preferred SS boundaries); thus, their termini are likely generated independently of the destined AGO paralog.

This cleavage pattern is consistent with RNase A-family endoribonucleases, such as ANG, which cleaves RNA at PyA (Yamasaki et al. 2009; Shigematsu and Kirino 2020) and cuts rRNA into fragments of 100–500nt (Shapiro et al. 1986). Further supporting this, a study showed that ANG and RNase 4 contribute to the biogenesis of mammalian sRNAs of 15–30 nt (Lai et al. 2023). It also reported rRFs from AGO-IP experiments in human HEK293T and mouse Hepa1-6 cells with similar end-nucleotide preferences: a 5′ adenosine and a 3′ cytidine or uridine, a pattern most pronounced here among the common rRFs. ANG may not be the sole source of these cuts, as most stress-induced tRNA halves persisted and did not change 3’ tRF levels in ANG-knockout cells (Su et al. 2019). Additionally, other members of the RNase A family cleave tRNAs under stress (Akiyama et al. 2019), suggesting multiple RNases may be involved in rRF production, and they remain to be identified.

Target genes were mostly shared between the datasets, but the same rRF rarely paired with the same gene in both. This observation raises the possibility that the same fragment engages different targets depending on the paralog that carries it. Yet CLASH captures only a sample of the interactions in a cell. Limited overlap of individual rRF-target pairs is expected when two datasets of different depths sample a large interaction space, so the extent of paralog-specific targeting remains undetermined. Similarly, the higher share of mRNA targets in 2UH-filtered AGO2 (Figure 1) might be related to AGO2’s slicer activity and its close association with canonical mRNA silencing, but it arises mainly at the filtering step and may therefore be technical. Moreover, the chimera orientation model we previously proposed for tRFs (Guan et al. 2021) did extend to rRFs in AGO1, whereas in AGO2 the shift was in the same direction but not significant.

We also compared our results with other known AGO-IP datasets and total sRNA sequencing studies involving rRFs (Wei et al. 2013; Li 2019), revealing similarities with CLASH rRFs and contrasts of AGO-IP and total sRNA datasets. The frequent CLASH rRFs lengths were comparable to AGO-loaded rRFs in human fibroblasts, *Drosophila*, and *Arabidopsis* (Wei et al. 2013), as seen with Mouse PAR-CLIP (Sarshad et al. 2018). The enrichment of similar rRF lengths across species may indicate a degree of conservation or that functional requirements and AGO-mediated protection against degradation constrain their size. While AGO-associated rRFs tend to originate from mature rRNAs, rRFs in total sRNA libraries are often terminal and enriched for 28S (Wei et al. 2013; Li 2019; Guan and Grigoriev 2021). Terminal rRFs may arise through a separate route, conceivably linked to pre-rRNA processing or turnover of mature rRNA ends, rather than entering the RNA interference pathway (Li et al. 2012; Guan and Grigoriev 2021). However, rRFs abundance varies across tissues, sex, population, and age across species (Asha and Soniya 2017; Cherlin et al. 2020; Guan and Grigoriev 2020). The factors governing rRF abundance and which AGOs participate in it remain unclear. Integrating total RNA and AGO-IP sequencing datasets may help address these questions, as neither dataset alone provides a definitive picture.

Hybridization between multiple subsequences in mRNAs and rRNA was observed (Matveeva and Shabalina 1993) long before RNAi was recognized. This led to a ribosome filter model (Mauro and Edelman 1997; Mauro and Edelman 2002), in which rRNA in the ribosome may bind/”select” transcripts and function in a regulatory role. However, those reported “ribosome filter” interactions lie largely within the more accessible ES regions and thus seem unrelated to rRFs (yet may act concurrently with rRFs). Can this model be a better explanation of regulation suggested by our observations? As different rRNA regions vary in accessibility and position, affecting their ability to interact with mRNA, only a few such regions would have an appreciable effect. Further, the model needs to account for the involvement of AGO. The fact that AGO-loaded fragments of these rRNAs are found within the mouse nucleus is orthogonal to this model. rRFs acting in the RNAi framework likely provide a better explanation, where their abundance and sequence complementarity would be the main driver of regulation, as with miRNAs and tRFs.

Future work should examine whether the variable end patterns of the dataset-specific rRFs persist once sampling depth is controlled, for example through repeated depth-matched downsampling. Depth matching between the present datasets is not straightforward because AGO1 reads cannot be deduplicated and therefore do not represent the same counting unit as UMI-deduplicated AGO2 reads. Paralog and protocol effects could be separated by carrying out AGO1 and AGO2 CLASH, and complementary sRNA sequencing in parallel, with comparable AGO expression levels, identical digestion and purification steps, UMI-tagged adapters, and replicates. Depletion of candidate nucleases such as ANG or RNase 4 could test the origin of the common cleavage signature. Finally, perturbation of select common and dataset-specific rRFs, combined with reporter assays carrying wild-type or motif-mutant target sites, would test whether the captured interactions regulate their targets.

Thus, our findings provide testable hypotheses: rRFs are generated independently of AGO loading, AGO paralogs differentially retain subsets of rRFs, and retention influences the possible targeting of transcripts they engage. Together, these results highlight the complexity and novelty of rRFs as potential regulatory molecules, and further experiments will shed light on the rRF function and their relationship with AGO proteins.

## Materials and Methods

To analyze the rRF-mRNA target interactions, we retrieved AGO1 CLASH data (accession numbers SRR959751-SRR959759) (Helwak et al. 2013) from the SRA database and AGO2 CLASH data (accession number GSE221572) (Hejret et al. 2023) from the GEO database. We used an in-house computational pipeline (Guan et al. 2025) developed in our previous study to identify rRF guide-target interactions across the two CLASH datasets. For AGO1, we used the Fastx_toolkit 0.0.13 (http://hannonlab.cshl.edu/fastx_toolkit/) to remove barcode and adapter sequences. We then aligned the reads to the T2T genome (using Bowtie 2 version 2.4.1, in --very-sensitive setting in end-to-end mode; (Langmead and Salzberg 2012)) to remove likely non-chimeric reads that fully aligned to it, and we considered the unaligned reads for chimera identification. The AGO2 dataset was preprocessed as described by Hejret et al., using Trimmomatic-0.39 (Bolger et al. 2014), and the preprocessed reads were aligned to the T2T genome as described for AGO1. Reads that did not align completely to the T2T genome were deduplicated separately for each library before chimera identification. Reads with identical full sequences were grouped, and within each group UMIs were clustered using UMItools-UMIclusterer 1.1.5 (directional method with default settings) (Smith et al. 2017), and each cluster was counted as one molecule, after which each UMI-based read was considered distinct. For AGO1, identical reads were collapsed within each library, and an rRF–target pair was considered supported by at least two independent chimeras. For AGO2, independent chimeras were defined using distinct UMIs after UMI-based deduplication. We detected rRF-target chimeras in two orientations, where the guide’s location on the hybrid read (5’ or 3’ relative to target) determined the orientation. To identify guide rRFs, the aligner maps the CLASH reads to the rRNA genes without mismatches. Preferring the longest guide isoform, it checks whether the read starts with a known rRNA sequence, verifies whether the next nucleotide belongs to the same rRNA, and stops at the first mismatch. If no rRNA match is found on the 5’ end, the same aligner checks the 3’ end of the hybrid read. After identifying the guide, we treated the remaining hybrid read as the target sequence and identified targets by aligning it against the T2T transcriptome (https://ftp.ensembl.org/pub/rapid-release/species/Homo_sapiens/GCA_009914755.4/ensembl/geneset/2022_07/) and genome (T2T-CHM13v2.0; https://www.ncbi.nlm.nih.gov/datasets/genome/GCF_009914755.1/) (Nurk et al. 2022), using BLAST (version 2.6.0; word size 7, default scoring matrix, e-value < 0.1). In the forward orientation, the rRF is at the 5’ end and the target at the 3’ end; in the reverse orientation, the reverse is true. Target sequences that constitute less than 20% of the read length were excluded. We considered reads as chimeras if the identified rRF and target covered more than 75% of the preprocessed CLASH read length, and we additionally excluded reads with mononucleotide sequences that are >80% of the guide and target sequence lengths, respectively.

We annotated targets and prioritized protein-coding transcripts when multiple hits shared the same e-value. To obtain high-confidence mRNA targets, we aligned these targets against miRNA, tRNA, and rRNA sequences using BLAST and removed targets with >90% identity from the mRNA target list. We then applied the 2UH filter, retaining only rRF-target interactions supported by at least two independent chimeras (i.e., identical rRF targeting the same target gene transcript and region such as 3’UTR). In AGO1, the independence of the same rRFs was supported either by target-fragment boundaries separated by at least five nucleotides or by recovery from independently prepared libraries after within-library sequence collapsing. In AGO2, independence was demonstrated through UMI-based deduplication. Only rRFs from such chimeras were considered in further analysis. We performed secondary structure analysis of rRFs as previously described (Guan and Grigoriev 2021), by downloading cis Watson-Crick base-pairing information for rRNAs from the RiboVision website (http://apollo.chemistry.gatech.edu/RiboVision/) and aligning CLASH rRFs against it to determine whether their boundaries fell within a paired region. To obtain the rRF-target hybridization minimum free energy and to predict secondary structure, we used RNAhybrid (version 2.1.2) (Krüger and Rehmsmeier 2006).

To identify potential binding motifs on rRFs, we limited the analysis to rRF isoforms paired with at least six distinct target genes, and selected the longest sequences detected for each target gene in the CLASH chimeric reads corresponding to each rRF isoform. We then used MEME (version 4.11.2) (Bailey et al. 2009) to search for motifs in these target sequences using default parameters and an equifrequent background model. Targets with e-value < 0.01 were included. FIMO (version 4.11.2) (Grant et al. 2011) was then used to find the best complementary match on the rRF sequence with a P-value < 0.001. We deemed a guide-target pair to contain a motif if the target’s MEME position P-value was < 0.05. Because shared rRF motifs are called on the same guide sequence, their coordinates are directly comparable; the positional agreement was quantified using the offset between motif start and end positions, as well as the interval Jaccard index, defined as the number of guide positions covered by both motifs divided by the number covered by either motif. To estimate the expected overlap in the absence of positional correspondence, we fixed motif widths and guide lengths and randomized only placement: for each shared rRF, the start of each motif was independently drawn from a uniform distribution over all positions in which a motif of that width could fit within the fragment, and the mean interval Jaccard index was recalculated across all shared rRFs. This procedure was repeated 5,000 times, and the empirical P value was computed as P = (b + 1)/(m + 1), as described below in the binding model test.

We examined the AGO1-4 Human (SRR048973 to SRR048979) (Hafner et al. 2010) and AGO2 Mouse PAR-CLIP (Sarshad et al. 2018) datasets, following the approach from our earlier study on rRF isoforms (Guan and Grigoriev 2021), in which preprocessed reads were aligned to the rRNA reference (using Bowtie 1.3.1 (Langmead et al. 2009)), with one T-to-C mismatch allowed and exact matches prioritized. rRFs shorter than 16 nucleotides were omitted. For each sample, the abundance of each rRF isoform was expressed as reads per million (RPM) of reads mapped to the human or mouse genome depending on the PAR-CLIP dataset. For the icSHAPE analysis, we employed the same method as before, collecting icSHAPE reactivity scores for cytoplasmic RNAs in live HEK293 cells from the UCSC Genome Browser, based on the hg38 genome (Sun et al. 2019). To compare these with T2T genome transcripts, we employed a chain file (hg38ToT2t.over.chain.gz) to align coordinates between the assemblies and used CrossMap to convert them (Zhao et al. 2014). We obtained scores for each nucleotide position within the target sequence identified from CLASH chimeric reads, as well as in the surrounding flanking sequence. Targets without icSHAPE scores (such as introns) were excluded. The secondary structure of mRNA was predicted using the RNAfold web server (Lorenz et al. 2011) and visualized in RNAcanvas (Johnson and Simon 2023).

To test the proposed binding model, we compared motifs from the two orientations by summing their bitscore profiles and normalizing each curve to unit mass, since each orientation contributed a different number of motifs. We computed two statistics to characterize differences in profile shape and center of mass. First, D_squared (D_sq) = ∑(Forward(position) - Reverse(position))^2^ quantifies how the two orientations distribute motif mass along the guide; squaring removes direction, so any difference increases the statistic regardless of which way it runs, and because the statistic is non-negative, only large values are informative. Second, D_signed(D_si) = ∑ Position * (Reverse(position) - Forward(position)) measures the difference in the center of mass between the curves in nucleotides. Positive values correspond to the arrangement predicted by the model, and this statistic was therefore compared with the upper tail alone. This one-sided comparison follows from the model’s directional prediction and was specified a priori, since a displacement in the opposite direction would contradict the model rather than support it; for D_sq, the comparison is one-tailed by construction. To compare these statistics with a null model distribution, we conducted a permutation test (10,000 iterations) at the rRF cluster level, using the clustering method as in previous study (Guan et al. 2025), since overlapping rRFs share the same sequence. In each permutation run, we assigned each cluster an independent Bernoulli(0.5) sign flip; if the flip was positive, the orientation labels of all rRFs in that cluster were swapped. Bitscore profiles were held fixed and the two summed curves were renormalized to unit mass after each relabeling, so the null distribution reflects only the random association between orientation and motif position relative to the AGO crosslinking site. For both statistics, the permutation P-value was the proportion of permuted statistics at least as large as the observed value, computed as (b + 1)/(m + 1), where b is the count of permutations exceeding the observed value, and m is the total number of permutations (Phipson and Smyth 2010). We obtained a 95% confidence interval for D_signed by resampling rRF clusters with replacement (10,000 bootstrap replicates), recomputing the statistic from each resampled set. Clusters, rather than individual rRFs, were used as the resampling unit, matching the permutation. To test whether the AGO2 shift was negligible rather than merely non-significant, we assessed whether the 95% bootstrap CI for the AGO2 center-of-mass difference lay entirely within equivalence margins of ±0.48, ±0.95, ±1.43 and ±1.90 nt, corresponding to 0.25, 0.5, 0.75 and 1.0 times the AGO1 shift of 1.90 nt.

Within each dataset, we identified high-confidence target sets from rRF-target pairs that passed the 2UH filter and selected targets supported by numerous UHs. We set the threshold at 1% of the maximum UH support value in the respective dataset and defined these targets as high-confidence.

## Acknowledgements

This work was supported by the Rutgers University funds.

Author Contributions: AG: Conceptualization, Funding acquisition, Investigation, Methodology, Project administration, Resources, Supervision, Writing – original draft, Writing – review and editing. SV: Investigation, Methodology, Visualization, Writing – original draft, Writing – review and editing.

